# SLIT1 promotes dendritic branching and increases the density of overlapping HOMER1 and VGLUT1 puncta in cultured mouse hippocampal neurons

**DOI:** 10.64898/2026.12.22.776051

**Authors:** Kenyu Nakamura, Kentaro Itagaki, Sae Sanaka, Sara Kamiya, Asumi Kubo, Momo Morikawa, Suguru Iwata, Yosuke Takei, Tetsuya Sasaki

**Affiliations:** Laboratory of Anatomy and Neuroscience, Department of Biomedical Sciences, Institute of Medicine, University of Tsukuba, 1-1-1 Tennodai, Tsukuba, Ibaraki 305-8577, Japan; College of Medicine, School of Medicine and Health Sciences, University of Tsukuba, 1-1-1 Tennodai, Tsukuba, Ibaraki 305-8577, Japan; College of Medical Sciences, School of Medicine and Health Sciences, University of Tsukuba, 1-1-1 Tennodai, Tsukuba, Ibaraki 305-8577, Japan; Master’s Program in Medical Sciences, Degree Programs in Comprehensive Human Sciences, Graduate School of Comprehensive Human Sciences, University of Tsukuba, 1-1-1 Tennodai, Tsukuba, Ibaraki 305-8577, Japan; Master’s and Doctoral Programs in Neuroscience, Degree Programs in Comprehensive Human Sciences, Graduate School of Comprehensive Human Sciences, University of Tsukuba, 1-1-1 Tennodai, Tsukuba, Ibaraki 305-8577, Japan

**Keywords:** ROBO1, SLIT1, dendritic branching, dendritic spines, excitatory synapses, hippocampal neurons, somatosensory cortex

## Abstract

Axon guidance cues have long been known to regulate axonal growth and pathfinding. Less is known about how they shape dendritic arbors or influence transitions between immature and mature spine morphologies. This study examined how SLIT1 affects dendritic growth in developing mouse hippocampal neurons and the density of overlapping excitatory synaptic markers along mature dendrites in culture. In the mouse primary somatosensory cortex, the Slit receptor Roundabout 1 (ROBO1) localized to apical dendrites at all five ages examined between postnatal days 8 and 36. In cultured mouse hippocampal neurons, ROBO1 was enriched at the tips of multiple neurites at 2 days in vitro (DIV2). Across two independent cultures, SLIT1 treatment from DIV2 to DIV8 increased mean total dendritic length by 143 μm and mean branch number by 3.19 per neuron relative to controls. Sholl analysis showed the greatest increases in complexity at proximal and intermediate distances from the soma. At DIV17, the mean spine-to-shaft fluorescence ratio was higher for ROBO1 than for green fluorescent protein in each of the five neurons examined (overall means, 1.77 vs. 0.70). The ROBO1 ratio was higher in 29 of the 30 individual spines. In separate cultures fixed at DIV17, postsynaptic HOMER1 puncta overlapping the presynaptic marker vesicular glutamate transporter 1 (VGLUT1) were counted along dendrites. The mean density of overlapping puncta was higher in SLIT1-treated neurons than in the corresponding PBS controls by 2.27 puncta per 10 μm at 24 h and 4.03 puncta per 10 μm at 48 h (both Holm-adjusted *P* < 0.01). At 6 h, the estimated difference was −0.34 puncta per 10 μm (95% CI −2.35 to 1.67). SLIT1 thus promotes dendritic branching during development and influences the local distribution of excitatory synaptic proteins at maturity. Spine-associated ROBO1 may mediate this local response.

**Graphical abstract:** 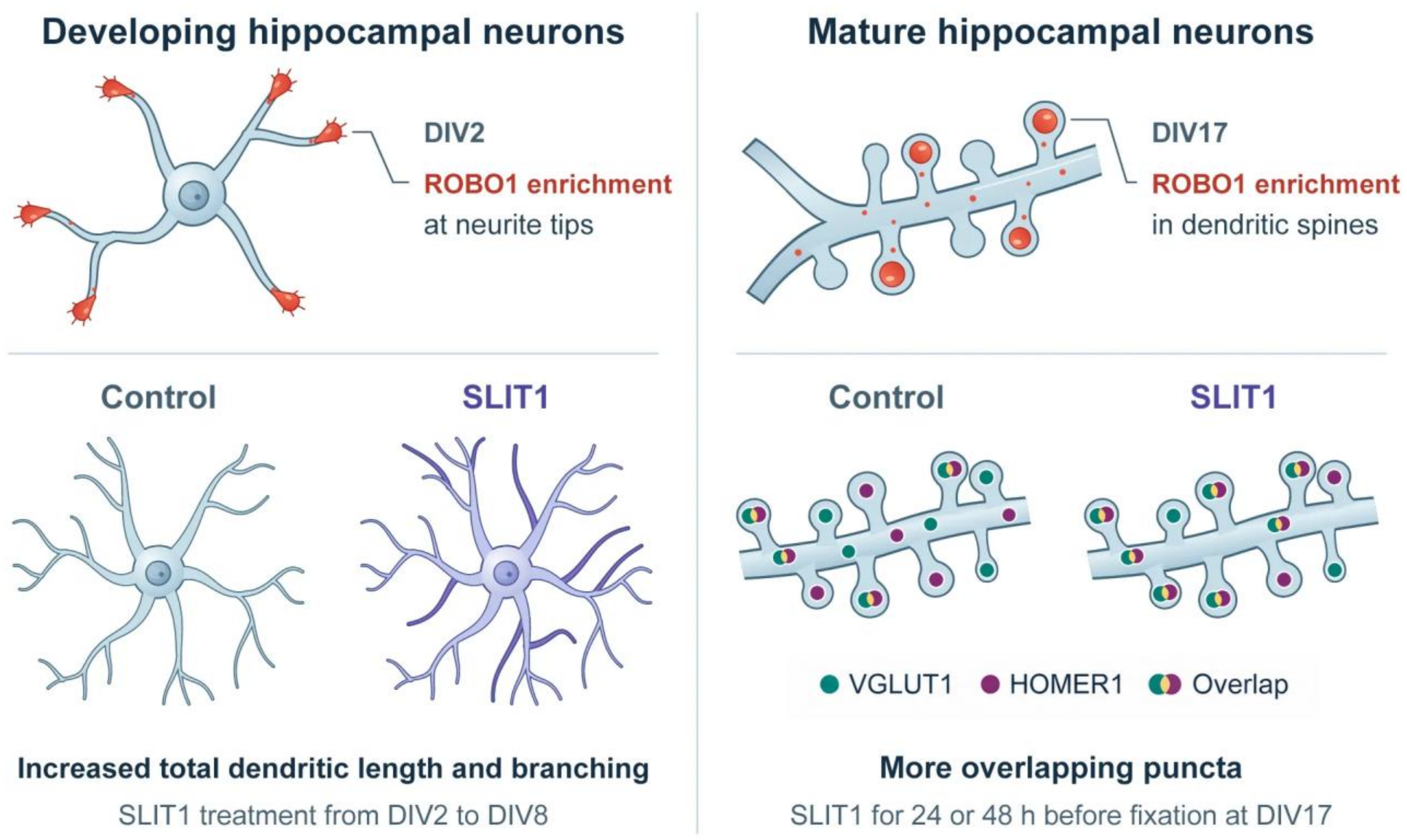

## 1. Introduction

As dendrites elongate and branch, they are more likely to encounter presynaptic axons (Goldman et al., 2013). A neuron can therefore acquire more excitatory contacts as its dendritic arbor expands, even if the density of contacts along individual branches remains constant. Several axon guidance cues influence both arbor growth and the local organization of synaptic proteins. In the developing cortex, semaphorin 3A (Sema3A) repels axons and attracts the apical dendrites of pyramidal neurons (Polleux et al., 2000). Sema3A also promotes dendritic growth and branching (Fenstermaker et al., 2004) and induces clustering of synapsin I and postsynaptic density protein 95 (PSD-95) without increasing spine density in cultured cortical neurons (Morita et al., 2006). Netrin-1 similarly promotes the recruitment of presynaptic and postsynaptic proteins to sites of axodendritic contact (Goldman et al., 2013).

Slit proteins bind Roundabout (Robo) receptors and mediate axonal repulsion (Brose et al., 1999). For example, SLIT2 repels developing hippocampal axons and induces growth cone collapse (Nguyen Ba-Charvet et al., 1999). In developing cortical neurons, SLIT1 repels axons while promoting dendritic growth and branching. Blocking Slit–Robo binding or expressing a dominant-negative Robo receptor reduces dendritic branching (Whitford et al., 2002). Whether SLIT1 also influences the distribution of excitatory synaptic proteins along mature dendrites remains unclear.

Transcripts encoding Slit ligands and Robo receptors persist in the adult rat brain (Marillat et al., 2002). In macaque cortex, *SLIT1* mRNA levels decline earlier after birth in sensory areas than in association areas and remain relatively high in the prefrontal cortex. *ROBO1* and *ROBO2* transcripts are widely distributed across cortical areas (Sasaki et al., 2010). In the adult macaque hippocampus, *SLIT1* and *ROBO1* mRNA signals are strongest in the granule cell layer of the dentate gyrus (Sasaki et al., 2020). The subcellular localization of ROBO1 protein may indicate where individual neurons respond to SLIT1. In the developing cortex, ROBO1 localizes to axonal growth cones (Alpár et al., 2014) and regulates the formation of apical neurites in pyramidal neurons (Gonda et al., 2013). Its distribution as hippocampal neurons mature is less well characterized.

Evidence for a synaptic role of Robo receptors comes from complementary experiments in vivo and in vitro. In mouse CA1 pyramidal neurons, postsynaptic ROBO2 is required for excitatory synapse formation on proximal dendrites. In coculture, vesicular glutamate transporter 1 (VGLUT1) accumulated in cortical axons contacting HEK293 cells expressing either ROBO1 or ROBO2 (Blockus et al., 2021). In female rats, knockdown of *Slit1* in the dentate gyrus reduced levels of the postsynaptic scaffolding protein HOMER1 and the amplitude of spontaneous excitatory postsynaptic currents (Xu et al., 2026). These observations leave open whether SLIT1 alters the spatial distribution of HOMER1 relative to glutamatergic terminals. Fluorescence microscopy provides a way to assess this spatial relationship by measuring the overlap of presynaptic and postsynaptic markers (Verstraelen et al., 2020).

The present study investigated ROBO1 localization and the effects of SLIT1 during neuronal maturation. *In situ* hybridization (ISH) was used to examine *Robo1* mRNA in the postnatal mouse brain. Immunohistochemical analysis focused on ROBO1 localization along apical dendrites in the primary somatosensory cortex. In cultured mouse hippocampal neurons, ROBO1 enrichment was assessed at the tips of immature neurites and in dendritic spines of mature neurons. Separate experiments tested whether SLIT1 altered dendritic length and branching during development and whether it affected the local distribution of excitatory synaptic proteins at maturity. To account for differences in arbor size, HOMER1 puncta overlapping VGLUT1 signal were quantified per unit length of dendrite.

## 2. Methods

### 2.1. Animals and ethical approval

We obtained pregnant ICR mice from Japan SLC, Inc. (Hamamatsu, Japan) for primary hippocampal cultures and male C57BL/6J mice from CLEA Japan, Inc. (Tokyo, Japan) for cortical immunohistochemistry. These mice were housed under pathogen-free conditions at the Laboratory Animal Resource Center, University of Tsukuba, on a 12-h light/12-h dark cycle with free access to food and water. The university’s Animal Experiment Committee approved the procedures for cell culture and immunohistochemistry (approval nos. 22-441, 23-448, 24-510, and 25-442). For ISH (Fig. 1A), male wild-type ICR mouse brain tissue was collected on postnatal day 15 (P15) at the University of Tsukuba. The University of Tsukuba approved the Slit/Robo project for fiscal years 2019 (no. 19-446) and 2020 (no. 20-434). We followed university guidelines for animal care and use and sought to minimize animal suffering and the number of animals used.

**Figure 1.**
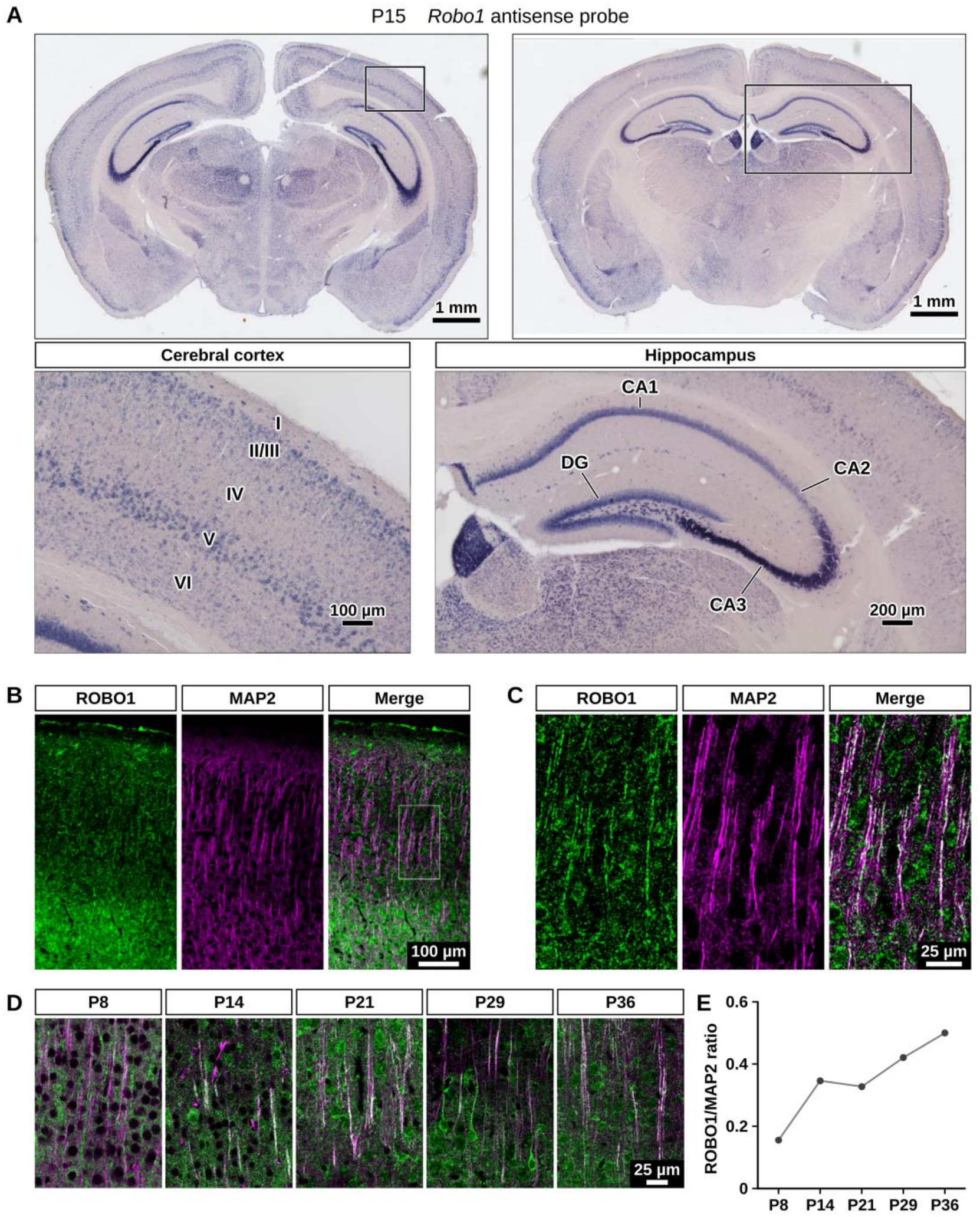
*In situ* hybridization and ROBO1 immunostaining in the postnatal mouse brain. **(A)** Two coronal sections of wild-type ICR mouse brain (male, P15) were hybridized with four pooled *Robo1* antisense riboprobes. Boxes mark the cortical (left) and hippocampal (right) fields enlarged below. Roman numerals indicate cortical layers. CA1, CA2, CA3, and DG (dentate gyrus) mark hippocampal subfields. Sections hybridized with the sense probes showed only faint staining (not shown). The distribution of the *Robo1* ISH signal was assessed qualitatively. Scale bars, 1 mm (both overviews), 100 μm (cortex) and 200 μm (hippocampus). **(B)** ROBO1 (green) and MAP2 (magenta) in the primary somatosensory cortex at P36. Panels (B–D) show maximum-intensity projections of tiled confocal z-stacks (63× oil objective, NA 1.40). Scale bar, 100 μm. **(C)** Enlargement of the boxed region in (B) showing ROBO1 along MAP2-positive apical dendrites. Scale bar, 25 μm. **(D)** Merged ROBO1 and MAP2 images at P8, P14, P21, P29, and P36. Scale bar, 25 μm. **(E)** Background-corrected ROBO1/MAP2 fluorescence ratio along apical dendrites near layer IV. Acquisition settings were identical across ages. Each point represents one mouse per age. Background-corrected fluorescence intensities were averaged across two fields in one section for each channel before the ROBO1/MAP2 ratio was calculated.

### 2.2. Hippocampal cultures and SLIT1 exposure

Pregnant ICR mice were euthanized by cervical dislocation on embryonic day 17 (E17). Hippocampi from six or seven embryos of undetermined sex from a single litter were pooled for each culture. Independent cultures came from different litters. Hippocampi were dissociated with trypsin and gentle trituration. Neurons were plated on polyethyleneimine and poly-L-lysine and transferred to serum-free medium after 2 h. Cultures for dendritic morphometry at 8 days in vitro (DIV8) received 2% NeuroBrew-21. All other cultures received 2% B-27 (Supplementary Methods SM1).

The dendritic growth assay compared cultures treated at DIV2 with recombinant mouse SLIT1 (500 ng/mL, R&D Systems) or an equal volume of phosphate-buffered saline (PBS). Neurons were fixed at DIV8 for immunolabeling and morphometry (Fig. 2C–F).

**Figure 2.**
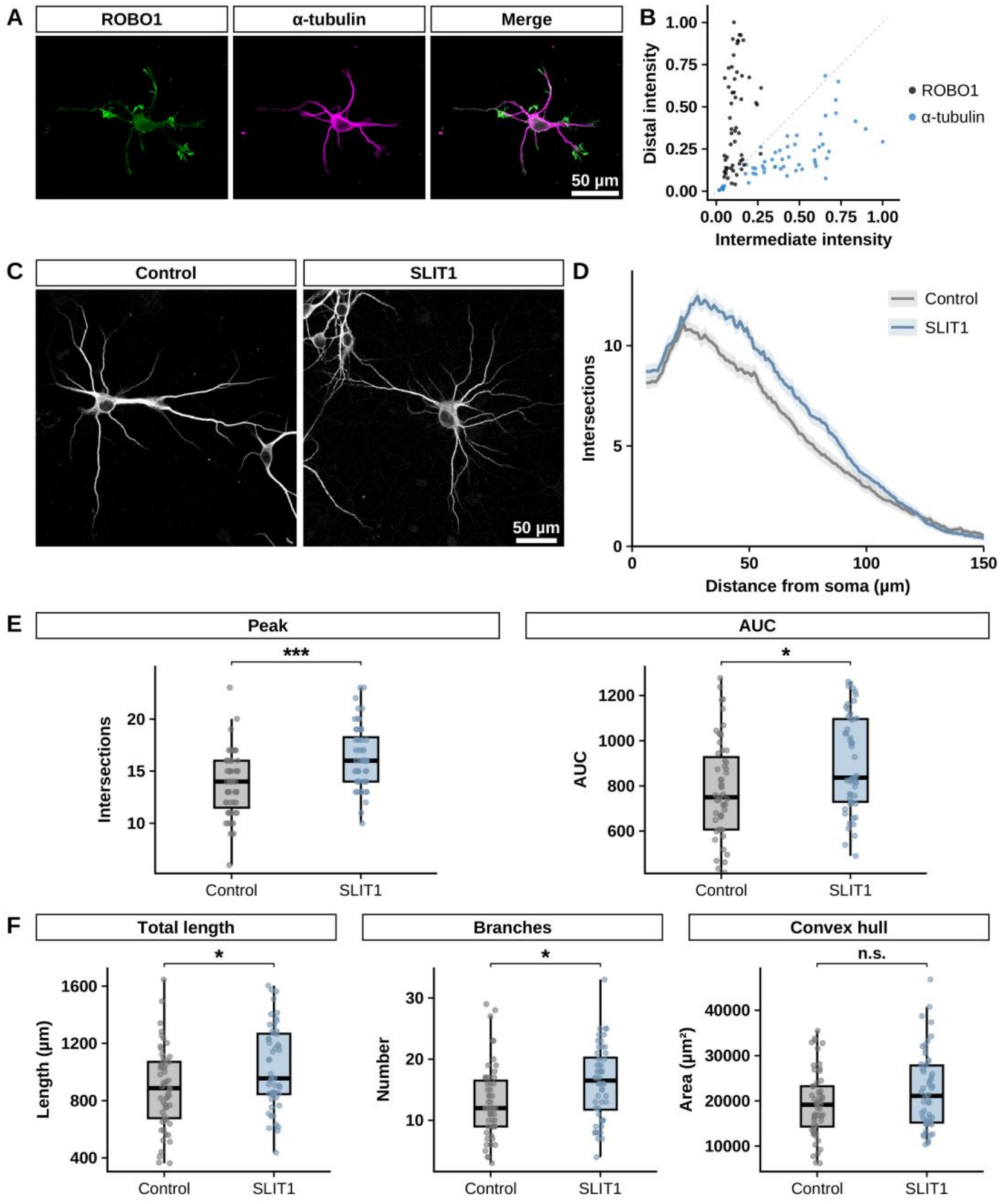
ROBO1 enrichment at neurite tips and dendritic responses to SLIT1. **(A)** ROBO1 (green) and α-tubulin (magenta) in a hippocampal neuron at DIV2. Scale bar, 50 μm. **(B)** Normalized fluorescence intensities in 56 neurites from eight neurons in one culture. The intermediate and distal regions spanned 20–70% and 90–100% of neurite length, respectively. Each point represents one neurite for one marker. The dashed line indicates equal intensities. For each marker, distal-to-intermediate ratios were averaged within each neuron. A paired *t*-test compared the ROBO1 and α-tubulin means across eight neurons (*P* = 6.28 × 10^−5^). **(C)** MAP2-positive dendrites at DIV8 after exposure to PBS (Control) or SLIT1 (500 ng/mL) from DIV2. Scale bar, 50 μm. **(D)** Sholl profiles at radii of 6–150 μm. Lines show group means and shading indicates ±1 SEM. The treatment × radius interaction was significant (*P* < 0.001, linear mixed-effects model adjusted for culture). Panels (D)–(F) show pooled data from 55 control and 52 SLIT1-treated neurons across two independent cultures. **(E)** Peak intersection count and area under the Sholl curve (AUC) over radii of 6–150 μm. **(F)** Total dendritic length, branch number, and convex hull area. In (E) and (F), each point represents one neuron. Boxes span the first to third quartiles, with a line at the median. Whiskers extend to the most extreme observations within 1.5 interquartile ranges of the box. Points are jittered horizontally only. We applied the Holm correction to Welch’s *t*-tests separately for all five Sholl measures and the three morphometric measures. \**P* < 0.05, \*\*\**P* < 0.001. The label n.s. indicates *P* ≥ 0.05.

For DIV17 experiments, neurons were transduced at DIV7 with an adeno-associated virus serotype 1 (AAV1) vector expressing enhanced green fluorescent protein (EGFP) under the human synapsin 1 promoter. EGFP delineated dendrites in the spine localization assay (Fig. 3A, B) and the synaptic marker assay (Fig. 3C, D). In the latter assay, neurons received SLIT1 (100 ng/mL) or an equal volume of PBS for 6, 24, or 48 h before fixation at DIV17. At each exposure duration, SLIT1-treated neurons were compared with their corresponding PBS controls. Chamber format, plating density, and vector volume varied across exposure protocols (SM1).

**Figure 3.**
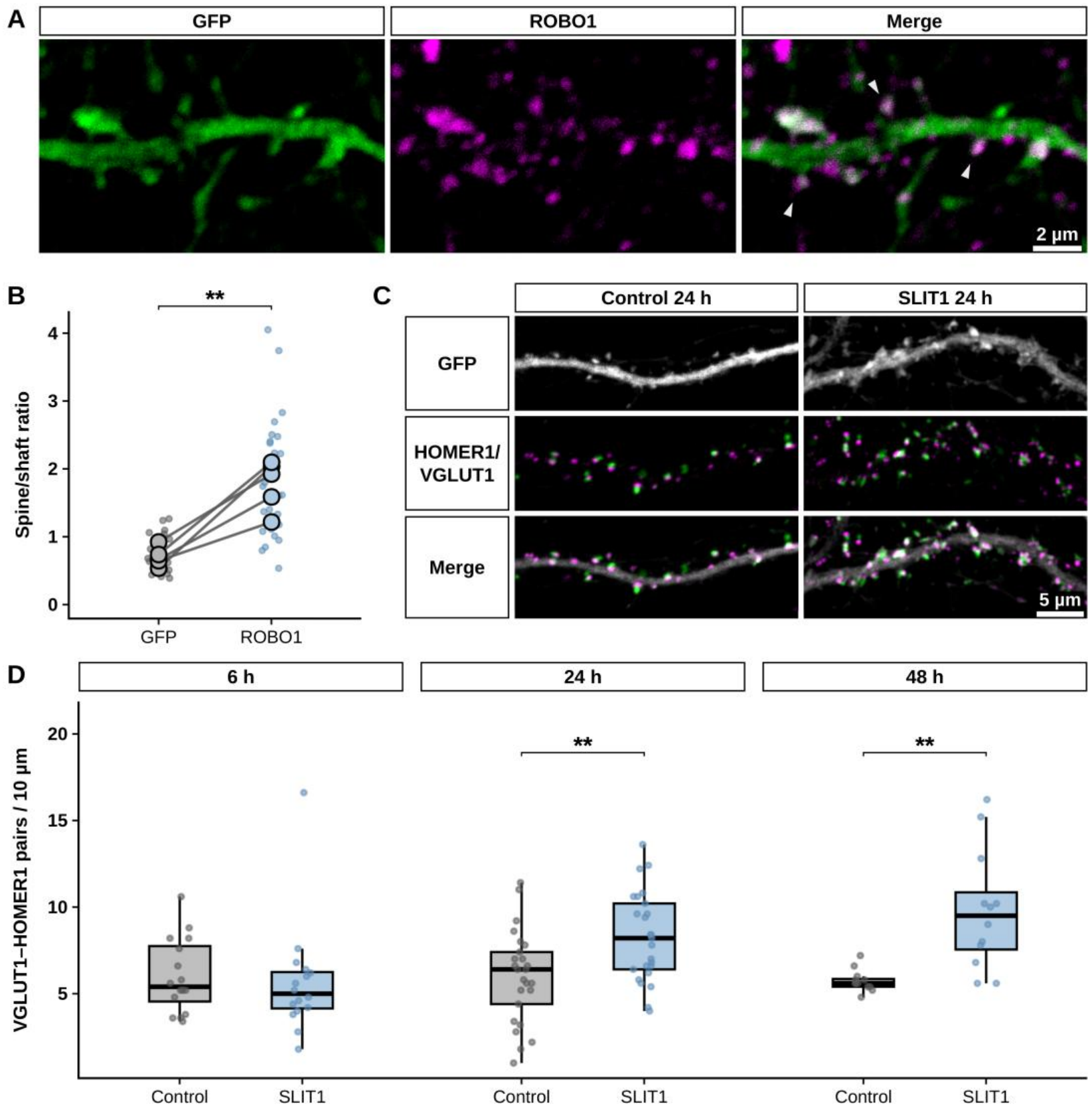
ROBO1 enrichment in dendritic spines and HOMER1–VGLUT1 overlap. **(A)** Antibody-amplified GFP (green) and ROBO1 (magenta) along a dendrite at DIV17. Arrowheads indicate spines with prominent ROBO1 labeling. We used the phalloidin channel (not shown) to define spine regions of interest. Scale bar, 2 μm. **(B)** GFP and ROBO1 spine-to-shaft fluorescence ratios. Small points represent 30 individual spines from five neurons in one culture. Each large point represents the mean for six spines from one neuron. Lines connect the two marker means for each neuron. The asterisks indicate the result of the paired *t*-test comparing the five pairs of neuronal means (*P* = 0.00290). An exploratory paired *t*-test treating 30 spines as independent observations yielded *P* = 3.28 × 10^−7^. **(C)** Dendrites at DIV17 after 24 h of exposure to PBS (Control) or SLIT1 (100 ng/mL). The top row shows native EGFP fluorescence in grayscale (labeled GFP). In both groups, the middle row shows HOMER1 (magenta) and VGLUT1 (green). The bottom row shows both markers in the same colors overlaid on the grayscale EGFP image. Scale bar, 5 μm. **(D)** Density of HOMER1 puncta overlapping VGLUT1 signal after 6, 24, or 48 h of exposure to PBS (Control) or SLIT1 (100 ng/mL). All cultures were fixed at DIV17. Each “pair” on the y-axis denotes one HOMER1 punctum overlapping VGLUT1 signal, regardless of how many VGLUT1 puncta it overlaps. Each point represents the mean density per 10 μm of dendrite across two 25-μm segments from one neuron. For one SLIT1-treated neuron at 24 h, we analyzed a single 25-μm segment. Each group included 16 neurons from one culture at 6 h, 25 neurons from two cultures at 24 h, and 12 neurons from one culture at 48 h. Boxes span the first to third quartiles, with a line at the median. Whiskers extend to the most extreme observations within 1.5 interquartile ranges of the box. Points are jittered horizontally only. Holm-adjusted *P* values from Welch’s *t*-tests were 0.733, 0.00715, and 0.00579 at 6, 24, and 48 h, respectively. \*\**P* < 0.01 in (B) and (D).

### 2.3. Postnatal brain histology

For single-label ISH (Sasaki et al., 2010), 40-μm coronal sections of P15 ICR mouse brain were hybridized with four pooled digoxigenin-labeled mouse *Robo1* antisense riboprobes (Supplementary Table S2) or sense probes. Bound probes were visualized with alkaline phosphatase and NBT/BCIP without counterstaining. The spatial distribution of the ISH signal was assessed qualitatively in bright-field images acquired with a Keyence BZ-X710 microscope (Fig. 1A).

Male C57BL/6J mice at P8, P14, P21, P29, and P36 were anesthetized with isoflurane followed by medetomidine, midazolam, and butorphanol before transcardial perfusion with PBS and 4% paraformaldehyde (PFA). Coronal sections (40 μm) of the primary somatosensory cortex were immunolabeled for ROBO1 and microtubule-associated protein 2 (MAP2). Tiled confocal stacks were acquired with a 63×/1.40 oil objective on a Leica TCS SP8 and displayed as maximum-intensity projections (Fig. 1B–D). Histological and imaging procedures are detailed in SM2.

### 2.4. Fluorescence imaging and ROBO1 localization

ROBO1 localization and SLIT1 responses were assessed in separate samples, with one or two cultures contributing to each comparison. Cultured neurons were fixed in 4% PFA and immunolabeled as detailed in SM2 and Supplementary Table S1. Images were acquired on a Leica TCS SP8 confocal microscope. Acquisition settings were identical within each quantitative comparison. Objective lenses and z-stack parameters are given in SM3. Maximum-intensity projections were generated in Fiji (ImageJ 1.54p) (Schindelin et al., 2012). Neurites and dendrites were traced with SNT 5.0.11 (Arshadi et al., 2021).

For cortical ROBO1 labeling (Fig. 1E), two fields near layer IV were sampled in one section from one mouse per age under identical acquisition settings at all five ages. Background-corrected fluorescence along MAP2-positive apical dendrites was averaged across both fields for each channel before calculation of a single ROBO1/MAP2 ratio per mouse. Fluorescence ratios were summarized descriptively across ages.

At DIV2, ROBO1 and α-tubulin fluorescence were measured in 56 neurites from eight neurons in one culture (Fig. 2A, B). Only neurites that could be traced in the α-tubulin channel without overlap with other processes were included. For each marker, mean intensity in the distal 10% of each neurite was divided by that in the intermediate segment (20–70% of neurite length). Region selection and signal normalization are described in SM3.

At DIV17, an antibody against green fluorescent protein (GFP) was used to amplify the EGFP signal and delineate spine-like protrusions. Phalloidin labeling defined the spine regions of interest (ROIs). For ROBO1 and GFP, the mean intensity in each spine ROI was divided by that in the adjacent shaft ROI. Six spines from each of five neurons in one culture were analyzed (Fig. 3A, B).

### 2.5. Dendritic morphology at DIV8

Neurons were selected for imaging if their MAP2-positive arbors were well developed, intact, and fully traceable. Investigators knew the treatment assignments during selection and imaging. All imaged neurons were included (55 controls and 52 SLIT1-treated neurons from two independent cultures). Total dendritic length, branch number, and convex hull area were measured for each neuron (Fig. 2C, F).

For Sholl analysis (Sholl, 1953), concentric circles were centered on the centroid of each manually outlined soma. Intersections were counted at 1-μm intervals. For radii of 6–150 μm, the five measures were peak intersection count, peak radius, area under the curve, centroid, and spread of the profile. SM3 describes the calculation of these measures (Fig. 2D, E).

### 2.6. Density of overlapping synaptic markers at DIV17

Native EGFP fluorescence delineated dendrites in cultures labeled for HOMER1 and VGLUT1. In merged images, investigators manually marked each HOMER1 punctum that overlapped VGLUT1 signal and counted it once, even if it overlapped multiple VGLUT1 puncta (Fig. 3C). Investigators knew the treatment assignments and assessed overlap visually without automated intensity thresholds, size cutoffs, or fixed distance criteria (SM3).

Counts were averaged across two 25-μm dendritic segments per neuron and expressed per 10 μm of dendrite. One SLIT1-treated neuron at 24 h contributed a single segment. At 6 and 48 h, each group comprised 16 and 12 neurons, respectively, from one culture per duration. At 24 h, two cultures contributed 7 and 18 neurons per group (25 per group in total, Fig. 3D).

### 2.7. Statistical analysis

Analyses were performed in R 4.6.1 (R Foundation for Statistical Computing, Vienna, Austria). Cultures from different litters served as biological replicates. Each neuron contributed one value per summary measure. For Welch’s *t*-tests involving two cultures, neuronal observations were pooled by treatment group across cultures. All *t*-tests were two-sided, with significance set at *P* < 0.05. Mean differences are reported with 95% confidence intervals where available. Treatment differences were calculated as SLIT1 minus PBS.

Distal-to-intermediate and spine-to-shaft ratios were averaged within neurons for each marker. Paired *t*-tests compared ROBO1 with α-tubulin across eight neurons at DIV2 and with GFP across five neurons at DIV17. The primary spine analysis used the five paired neuronal means to account for sampling multiple spines from the same cell. An exploratory paired *t*-test treated the 30 spines as independent observations.

A linear mixed-effects model tested the treatment × radius interaction for Sholl counts. Fixed effects included treatment, radius modeled with a natural spline, their interaction, and culture. A random intercept for each neuron accounted for repeated measurements across radii (SM3).

Welch’s *t*-tests compared the SLIT1 and PBS groups for the five Sholl measures and the three morphometric measures. For punctum density, a separate Welch’s *t*-test compared the two groups at each exposure duration. Holm correction was applied separately to the five Sholl comparisons, the three morphometric comparisons, and the three punctum density comparisons.

## 3. Results

### 3.1. ROBO1 localizes to apical dendrites in the postnatal somatosensory cortex

Postnatal mouse brain sections were examined by *in situ* hybridization for *Robo1* mRNA and by immunohistochemistry for ROBO1 protein. At P15, hybridization with four pooled antisense riboprobes clearly delineated a superficial band and a deeper band separated by a more lightly stained zone in the cerebral cortex (Fig. 1A). In the hippocampus, staining followed the curvature of the pyramidal cell layer and outlined both blades of the dentate gyrus. Sections hybridized with the sense probes showed only faint staining (not shown). The spatial distribution of the *Robo1* ISH signal was assessed qualitatively.

Double immunolabeling for ROBO1 and MAP2 revealed the cellular distribution of ROBO1 protein in the primary somatosensory cortex. At P36, ROBO1 immunoreactivity was present across cortical layers and was particularly prominent in neuronal somata and dendrites in layers II/III and V (Fig. 1B). In the enlarged field, ROBO1 labeling followed the course of vertically oriented MAP2-positive processes extending from layer V toward the pial surface (Fig. 1C). These observations localized ROBO1 to both neuronal somata and apical dendrites in the P36 cortex.

Dendritic labeling was compared across five postnatal ages under identical acquisition settings (Fig. 1D). ROBO1 immunoreactivity along MAP2-positive dendrites was faint at P8, more distinct at P14 and P21, and most prominent at P29 and P36. For each marker, background-corrected fluorescence along apical dendrites near layer IV was averaged across two fields of a single section. The ratio of these means yielded one ROBO1/MAP2 value per mouse (one mouse per age, Fig. 1E). The ratio was lowest at P8 and highest at P36. The P14 and P21 values were similar and both were below the P29 value. Across this series, ROBO1 was detectable along apical dendrites from P8 onward, with stronger labeling at the later ages.

### 3.2. ROBO1 concentrates at the tips of immature hippocampal neurites

At DIV2, cultured hippocampal neurons were immunostained for ROBO1 and α-tubulin to determine how the two proteins were distributed along immature neurites. In the neuron shown in Fig. 2A, ROBO1 labeling extended from the soma into several processes and was particularly intense at their distal ends. The α-tubulin signal was strongest along the shafts of the same processes. Distal ROBO1 enrichment was therefore evident in multiple neurites of a single neuron.

The analysis of distal enrichment included 56 neurites from eight neurons in one culture (Fig. 2B). For each neurite, the distal 10% was compared with the intermediate segment spanning 20–70% of its length. In most neurites, distal fluorescence exceeded intermediate fluorescence for ROBO1, whereas the opposite pattern predominated for α-tubulin. Distal-to-intermediate ratios were averaged within each neuron to obtain eight paired measurements. The mean ratio was higher for ROBO1 than for α-tubulin (mean paired difference, 3.42, 95% CI 2.47–4.37, paired *t*-test, *P* = 6.28 × 10^−5^). The paired comparison across neurons thus confirmed the distal enrichment of ROBO1 relative to α-tubulin.

### 3.3. SLIT1-treated neurons have longer, more highly branched dendrites at DIV8

To determine how SLIT1 affected dendritic growth, MAP2-positive arbors were traced at DIV8 after exposure to SLIT1 (500 ng/mL) or PBS from DIV2 (Fig. 2C). The analysis included 52 SLIT1-treated neurons and 55 controls from two independent cultures. The first culture contributed 31 treated neurons and 30 controls, and the second contributed 21 treated neurons and 25 controls. For each neuron, the number of dendritic intersections with concentric circles centered on the soma defined its Sholl profile. In both cultures, SLIT1-treated neurons had higher mean peak intersection counts and a larger mean area under the Sholl curve than controls.

To identify where the arbors differed, mean intersection counts were compared as a function of distance from the soma (Fig. 2D). In both groups, mean intersection counts rose to a peak near the soma and declined at larger radii. At 50 μm, the mean count was 10.42 with SLIT1 and 8.62 with PBS, a difference of 1.80 intersections. At 120 μm, the corresponding counts were 1.71 and 1.60, a difference of only 0.11. A linear mixed-effects model adjusted for culture detected a treatment × radius interaction over the 6–150 μm range (*P* < 0.001). The increase in intersection counts with SLIT1 was most pronounced at proximal and intermediate distances from the soma.

Two complementary measures quantified dendritic complexity in the pooled sample (Fig. 2E). For each neuron, the peak count captured the maximum number of intersections at any one radius, whereas the area under the Sholl curve integrated the counts across radii. The mean peak intersection count was 19.0% higher with SLIT1 than with PBS (16.38 vs. 13.76, mean difference, 2.62, 95% CI 1.46–3.79, Holm-adjusted *P* = 1.04 × 10^−4^). The mean area under the curve over radii of 6–150 μm was 16.9% larger (901.7 vs. 771.5, mean difference, 130, 95% CI 44.3–216, Holm-adjusted *P* = 0.0133). Peak radius, centroid, and spread did not differ significantly between groups (all Holm-adjusted *P* ≥ 0.49). The increase in dendritic complexity with SLIT1 was evident in both the peak count and the area under the Sholl curve.

The dendritic tracings provided direct measures of total length, branch number, and the planar area spanned by each arbor (Fig. 2F). Mean total dendritic length was 143 μm greater in SLIT1-treated neurons than in controls (95% CI 34.2–252 μm, Holm-adjusted *P* = 0.0211). The SLIT1 group averaged 3.19 more branches per neuron (95% CI 0.90–5.48, Holm-adjusted *P* = 0.0201). The mean difference in convex hull area was 2,931 μm^2^ (95% CI −124 to 5,987 μm^2^, Holm-adjusted *P* = 0.0599). At DIV8, SLIT1-treated neurons thus had longer, more highly branched dendritic arbors.

### 3.4. ROBO1 is enriched in dendritic spines of mature hippocampal neurons

At DIV17, ROBO1 and GFP fluorescence were compared between individual dendritic spines and the immediately adjacent shafts. ROBO1 puncta were visible along the shaft and in a subset of protrusions outlined by antibody-amplified GFP fluorescence (Fig. 3A). The spine-to-shaft fluorescence ratio exceeded 1 in 26 of 30 phalloidin-labeled spines for ROBO1 and in 5 of 30 for GFP. When both markers were compared within the same spine, the ratio was higher for ROBO1 than for GFP in 29 of 30 spines (Fig. 3B). The paired measurements thus showed preferential localization of ROBO1 to spines relative to GFP.

To assess consistency across neurons, the primary analysis compared paired measurements from five neurons in one culture. Each measurement represented the mean ratio for six spines. The means across neurons were 1.77 for ROBO1 and 0.70 for GFP (mean paired difference, 1.07, 95% CI 0.612–1.526, paired *t*-test, *P* = 0.00290). An exploratory paired analysis of the 30 spines as independent observations yielded the same mean difference (1.07, 95% CI 0.737–1.401, *P* = 3.28 × 10^−7^). In all five neurons, the mean spine-to-shaft ratio exceeded 1 for ROBO1 and was below 1 for GFP.

### 3.5. SLIT1 increases the density of overlapping HOMER1 and VGLUT1 puncta at 24 and 48 h

To assess the distribution of excitatory synaptic markers along mature dendrites, separate cultures were exposed to SLIT1 (100 ng/mL) or PBS for 6, 24, or 48 h before fixation at DIV17. In the 24-h images, native EGFP fluorescence delineated dendritic segments bearing puncta labeled for postsynaptic HOMER1 and presynaptic VGLUT1 (Fig. 3C). The merged images showed discrete sites of overlap interspersed with puncta labeled for a single marker. Both control and SLIT1-treated dendrites thus contained multiple sites where HOMER1 puncta overlapped VGLUT1 signal.

The density of overlapping puncta was compared between treatment groups separately for each exposure duration (Fig. 3D). Each neuron contributed one density estimate, expressed as the number of HOMER1 puncta overlapping VGLUT1 signal per 10 μm of dendrite. A HOMER1 punctum that overlapped multiple VGLUT1 puncta was counted only once. At 6 h, the mean difference (SLIT1 minus PBS) was −0.34 puncta per 10 μm (95% CI −2.35 to 1.67, Holm-adjusted *P* = 0.733, 16 neurons per group from one culture). At 24 h, the mean density in the SLIT1 group exceeded that in controls by 2.27 puncta per 10 μm (95% CI 0.78– 3.76, Holm-adjusted *P* = 0.00715, 25 neurons per group from two cultures). At 48 h, the mean difference was 4.03 puncta per 10 μm (95% CI 1.82–6.25, Holm-adjusted *P* = 0.00579, 12 neurons per group from one culture). After Holm correction, the density of HOMER1 puncta overlapping VGLUT1 signal was significantly higher in the SLIT1 group than in controls at 24 and 48 h.

## 4. Discussion

This study examined how SLIT1 influences the growth of hippocampal dendrites and the distribution of excitatory synaptic proteins along their branches. During early development in culture, SLIT1 increased total dendritic length and branch number (Fig. 2C–F). In separate cultures examined at DIV17, exposure to SLIT1 for 24 or 48 h increased the density of postsynaptic HOMER1 puncta overlapping presynaptic VGLUT1 signal (Fig. 3C, D). A larger arbor provides more opportunities for contact with axons (Goldman et al., 2013), even at a constant density of contacts. Quantifying marker overlap per unit length at DIV17 showed that the SLIT1 response was also detectable along individual dendritic segments. The findings implicate SLIT1 in both the growth of the arbor and the local organization of excitatory synaptic proteins.

### 4.1. ROBO1 localization and the spatial pattern of dendritic growth

The distribution of ROBO1 in the postnatal cortex provides an anatomical context for a dendritic response to Slit. ROBO1 regulates the formation of apical neurites in developing cortical pyramidal neurons (Gonda et al., 2013). At P15, qualitative assessment of the ISH signal revealed two distinct cortical bands (Fig. 1A). Double immunolabeling resolved ROBO1 protein along MAP2-positive apical dendrites in the primary somatosensory cortex at all five ages examined (Fig. 1B–E). Dendritic ROBO1 labeling was most pronounced in the P29 and P36 sections. ROBO1 thus localized to apical dendrites throughout the postnatal period sampled, from P8 to P36.

In immature hippocampal neurons, the distribution of ROBO1 points to multiple sites of potential responsiveness within a single cell. Developing hippocampal neurons initially extend several morphologically similar processes before one differentiates into the axon (Dotti et al., 1988). In the developing cortex, ROBO1 localizes to axonal growth cones (Alpár et al., 2014). In hippocampal cultures at DIV2, several neurites on the same neuron displayed prominent ROBO1 labeling at their tips. Comparing the distal and intermediate regions of each neurite showed that ROBO1 was concentrated at the tip, whereas α-tubulin was more abundant along the shaft (Fig. 2A, B). This distribution places ROBO1 at multiple growing tips during early neurite extension.

The Sholl profiles help explain how SLIT1 altered the architecture of the developing arbor. SLIT1 promotes dendritic growth and branching in cortical neurons (Whitford et al., 2002). In both hippocampal cultures, SLIT1 increased the peak intersection count and the area under the Sholl curve. SLIT1-treated neurons averaged 1.80 more intersections than controls at 50 μm, but the profiles nearly converged at 120 μm, where the difference was 0.11 (Fig. 2D, E). An individual branch can intersect a Sholl circle more than once. Direct tracing established that the treated neurons also had more branches and greater total dendritic length (Fig. 2F). SLIT1 thus promoted arbor growth, with the largest increases in complexity at proximal and intermediate distances from the soma.

### 4.2. ROBO1 in spines and the local distribution of excitatory synaptic markers

At DIV17, ROBO1 was enriched in dendritic spines relative to the adjacent shaft (Fig. 3A, B). Because spines and shafts differ in geometry, the GFP signal in the same two regions provided a local reference for interpreting ROBO1 fluorescence. The spine-to-shaft ratio was higher for ROBO1 than for GFP in 29 of 30 spines. In all five neurons, the mean ratio exceeded 1 for ROBO1 and was below 1 for GFP. This consistency across neurons identifies the spine as a site of preferential ROBO1 accumulation along mature dendrites.

The relationship between SLIT1 and HOMER1 can be examined at the level of both protein abundance and localization. In female rats, *Slit1* knockdown in the dentate gyrus reduced HOMER1 protein levels and the amplitude of spontaneous excitatory postsynaptic currents (Xu et al., 2026). The present analysis addressed the spatial distribution of HOMER1 relative to glutamatergic terminals. A single HOMER1 punctum contributed only once to the count, even when it overlapped several VGLUT1 puncta. All groups were examined at DIV17, and each SLIT1 group was compared with its own vehicle control because plating conditions varied across exposure durations. At 6 h, the 95% confidence interval for the mean difference in density included zero (−2.35 to 1.67 puncta per 10 μm). At 24 and 48 h, SLIT1 increased the density by 2.27 and 4.03 puncta per 10 μm, respectively (Fig. 3D). Both the 24-h and 48-h comparisons therefore support a role for SLIT1 in the local organization of HOMER1 relative to glutamatergic terminals.

Two cellular events could account for the increase in overlapping puncta. Overlapping HOMER1 and VGLUT1 signals indicate putative synaptic contacts, although some overlap may arise by chance in projected images (Verstraelen et al., 2020). At existing contacts, recruitment of HOMER1, VGLUT1, or both could make previously undetectable sites of overlap visible. Alternatively, an axon and a dendrite could form a new contact at which both markers accumulate. Activity-dependent remodeling of Homer clusters in hippocampal neurons (Inoue et al., 2007) and changes in NMDA receptor cluster intensity independent of cluster density (Takei et al., 2015) illustrate how protein content can vary at individual sites. Tracking the same axonal and dendritic segments over time could help distinguish these events. The higher density of overlapping puncta could therefore reflect protein recruitment at existing sites, the formation of new contacts, or both.

Other guidance cues provide precedents for local changes in synaptic protein distribution. In cortical neurons, Sema3A promotes clustering of synapsin I and PSD-95 without increasing spine density (Morita et al., 2006). This response involves phosphorylation of collapsin response mediator protein 1 (Yamashita et al., 2007). Netrin-1 also recruits presynaptic and postsynaptic proteins to sites of axodendritic contact (Goldman et al., 2013). The distinction between spine number and protein clustering is particularly relevant here because the SLIT1 assay measured marker overlap along dendrites. Together, these findings suggest that guidance cues can influence the molecular composition of contacts along established branches.

### 4.3. Candidate mechanisms and implications for circuit development

The enrichment of ROBO1 in dendritic spines raises the question of whether this receptor contributes to the increase in HOMER1–VGLUT1 overlap observed after SLIT1 exposure. In coculture, VGLUT1 accumulated in axons contacting HEK293 cells expressing either ROBO1 or ROBO2 (Blockus et al., 2021). In vivo, postsynaptic ROBO2 was required for the formation of a subset of excitatory inputs onto proximal CA1 dendrites (Blockus et al., 2021). In a mouse seizure model, hippocampal *Robo1* knockdown reduced CA1 spine density (Liu et al., 2023). These observations make spine-associated ROBO1 a candidate mediator of the response to SLIT1 in hippocampal cultures.

The local availability of ROBO1 depends on receptor targeting and surface exposure. In commissural axons, endocytosis and recycling of ROBO1 regulate sensitivity to Slit (Kinoshita-Kawada et al., 2019). Domain mapping identified a region of myosin Id that mediates spine localization (Koshida et al., 2018) and could similarly reveal how ROBO1 reaches spines. Dendritic transport helps regulate the local supply of synaptic proteins (Nakamura et al., 2026). For example, NMDA receptor activation regulates degradation and synthesis of the motor protein KIF17 within dendrites (Iwata et al., 2020). Surface labeling could distinguish membrane-associated ROBO1 from the total receptor pool. The fraction of ROBO1 exposed at the spine surface may thus determine local sensitivity to SLIT1.

A related question is how a signal received at the spine surface might influence the local cytoskeleton. The adaptor protein Nck2 mediates SLIT1-induced changes in cortical neuron morphology (Round and Sun, 2011). In migrating forebrain cells, Slit promotes Cdc42 inactivation through srGAP1 (Wong et al., 2001), whereas sustained local Cdc42 activation supports enlargement of hippocampal spines (Murakoshi et al., 2011). Imaging Cdc42 activity in individual spines and adjoining shafts could reveal how the response to SLIT1 varies within a dendrite. Cdc42 is thus a candidate link between Slit signaling and local changes in spine structure.

Regional differences in cortical maturation provide a broader context for these findings. In macaques, *SLIT1* expression declines earlier in sensory areas than in the prefrontal cortex (Sasaki et al., 2010). In marmosets, the postnatal decline in spine density after its peak at three months is steeper in primary visual cortex than in prefrontal cortex (Oga et al., 2013). Spine loss also varies across medial prefrontal areas (Sasaki et al., 2015) during a period of changing expression of axon guidance genes (Sasaki et al., 2014). Comparing cortical areas within a single species could reveal whether postnatal changes in *SLIT1* expression parallel changes in dendritic spine density.

If spine-associated ROBO1 mediates the response to SLIT1, reducing postsynaptic ROBO1 should attenuate the increase in HOMER1–VGLUT1 overlap. Comparing marker overlap and excitatory currents after postsynaptic *Robo1* knockdown and rescue across additional cultures would test receptor dependence and the functional significance of the spatial response. Together, the findings implicate SLIT1 in dendritic branching during development and identify spine-associated ROBO1 as a candidate mediator of its effects on the distribution of excitatory synaptic proteins in mature neurons.

## Abbreviations

AAV1: adeno-associated virus serotype 1
AUC: area under the curve
BSA: bovine serum albumin
CI: confidence interval
DAPI: 4′,6-diamidino-2-phenylindole
DG: dentate gyrus
DIV: days in vitro
E: embryonic day
EGFP: enhanced green fluorescent protein
F-actin: filamentous actin
GFP: green fluorescent protein
HBSS: Hanks’ balanced salt solution
ICC: immunocytochemistry
IHC: immunohistochemistry
IQR: interquartile range
ISH: *in situ* hybridization
KIF17: kinesin family member 17
MAP2: microtubule-associated protein 2
MEM: minimum essential medium
NA: numerical aperture
NBT/BCIP: nitro blue tetrazolium/5-bromo-4-chloro-3-indolyl phosphate
NMDA: N-methyl-D-aspartate
P: postnatal day
PB: phosphate buffer
PBS: phosphate-buffered saline
PFA: paraformaldehyde
PSD-95: postsynaptic density protein 95
Robo: Roundabout
ROI: region of interest
Sema3A: semaphorin 3A
SEM: standard error of the mean
SNT: Simple Neurite Tracer
srGAP1: Slit–Robo Rho GTPase-activating protein 1
VGLUT1: vesicular glutamate transporter 1

## Data availability

The numerical data underlying the analyses and figures, together with the original microscopy images supporting the main findings, are available from the corresponding authors upon reasonable request. These data will be deposited in a public repository before publication of the peer-reviewed article.

## Declaration of competing interest

The authors declare that they have no competing interests.

## Funding

This study was supported by JSPS KAKENHI Grant Numbers 19K08065, 22K07611, and 26K10485 and by MEXT KAKENHI Grant Number 19H05201 (Grant-in-Aid for Scientific Research on Innovative Areas, “Multiscale Brain”). T.S. also received support from the Foundation for Advanced Medical Research, the Naito Foundation, the Takeda Science Foundation, the Kawano Masanori Memorial Public Interest Incorporated Foundation for Promotion of Pediatrics, the Taiju Life Social Welfare Foundation, the Life Science Foundation of Japan, the Nakatomi Foundation, the Mishima Kaiun Memorial Foundation, the Kanehara Ichiro Memorial Foundation for Medical Science and Medical Care, and the Foundation for Pharmaceutical Research. Additional support came from the NIBB Collaborative Research Program and Advanced Animal Model Support under MEXT KAKENHI Grant Number 16H06276 awarded to T.S.

## CRediT authorship contribution statement

**Kenyu Nakamura** Methodology, Investigation, Formal analysis, Visualization, Writing – original draft, Writing – review & editing.

**Kentaro Itagaki** Methodology, Investigation.

**Sae Sanaka** Investigation, Writing – review & editing.

**Sara Kamiya** Writing – review & editing.

**Asumi Kubo** Investigation, Writing – review & editing.

**Momo Morikawa** Methodology, Writing – review & editing.

**Suguru Iwata** Methodology, Writing – review & editing.

**Yosuke Takei** Conceptualization, Supervision, Resources.

**Tetsuya Sasaki** Conceptualization, Supervision, Resources, Investigation (*in situ* hybridization and bright-field imaging for Fig. 1A), Formal analysis, Visualization, Funding acquisition, Writing – original draft, Writing – review & editing.

## Acknowledgments

We thank Yoshitoku Watabe for acquiring the confocal images of immunostained brain sections shown in Fig. 1B–D, Kyoko Kishi for valuable discussions and critical feedback, and Yui Kurama for technical assistance. We also thank the Organization for Open Facility Initiatives at the University of Tsukuba for access to bright-field and confocal microscopes.

## Declaration of generative AI and AI-assisted technologies in manuscript preparation

The authors used ChatGPT (OpenAI) to help revise the English text, organize references, and check consistency among the manuscript, figure captions, and supplementary tables. The authors are responsible for verifying and editing this material and take full responsibility for the final content.

## Supplementary Methods

### SM1. Hippocampal cultures and treatment conditions

#### Tissue dissociation and chamber preparation

Hippocampi were dissected in Ca^2+^/Mg^2+^-free Hanks’ balanced salt solution (HBSS) containing phenol red (084-08345, Wako) and incubated in 0.25% trypsin (15090-046, Gibco) for 15 min at 37 °C. After removal of the trypsin, the tissue was washed twice with 2 mL of HBSS and allowed to settle for 5 min between washes. Gentle trituration in 50 μL of HBSS (approximately 60 strokes) yielded a single-cell suspension.

Chambers were coated with 0.04% polyethyleneimine (P3143, Sigma-Aldrich) for 2 h, washed twice with distilled water, and coated overnight at room temperature with 0.1 mg/mL poly-L-lysine (P2636, Sigma-Aldrich). After two further washes with distilled water, the chambers were equilibrated overnight in plating medium.

#### Plating and maintenance media

The plating medium comprised glutamine-free minimum essential medium (MEM, 11090-081, Gibco) with 10% horse serum (16050-122, Gibco), 33 mM glucose (13057-35, Nacalai Tesque), 2 mM GlutaMAX (35050-061, Gibco), and 1 mM sodium pyruvate (199-03062, Wako). After 2 h at 37 °C in a humidified atmosphere containing 5% CO2, the plating medium was replaced with 450 μL per well of serum-free MEM containing the same concentrations of glucose, GlutaMAX, and sodium pyruvate. Supplements were 2% NeuroBrew-21 (130-093-566, Miltenyi Biotec) for DIV8 morphometry and 2% B-27 Supplement (50×, serum free, 17504-044, Gibco) for all other experiments.

#### SLIT1 and EGFP labeling

Recombinant mouse SLIT1 (5199-SL-050, R&D Systems) was reconstituted in PBS at 100 μg/mL, divided into 50-μL aliquots, and stored at −80 °C. The AAV1-SYN1-EGFP stock was pAAV[Exp]-SYN1>EGFP:WPRE (VB010000-9589pzj, VectorBuilder, 2.21 × 10^12^ genome copies/mL). For the 6-, 24-, and 48-h exposures ending at DIV17, treatment began at DIV17, DIV16, and DIV15, respectively.

#### Chamber format, plating density, and vector volume

| **Assay and group** | **Chamber** | **Cells per well** | **AAV1 per well** |
|---|---|---|---|
| Fig. 2A, B · DIV2 | Millicell EZ Slide | 10,000 | — |
| Fig. 2C–F · DIV8, culture 1 | ibidi 8-well | 20,000 | — |
| Fig. 2C–F · DIV8, culture 2 | ibidi 8-well | 20,000 | — |
| Fig. 2C–F · DIV8, culture 2 | ibidi 12-well | 10,000 | — |
| Fig. 3A, B · DIV17 | Millicell EZ Slide | 10,000 | 0.2 μL |
| Fig. 3D · 6 h | ibidi 8-well | 8,000 | 0.2 μL |
| Fig. 3C, D · 24 h | ibidi 12-well | 2,500–5,000 | 0.1 μL |
| Fig. 3D · 48 h | ibidi 12-well | 5,000 | 0.2 μL |

Cell numbers in DIV8 culture 2 reflect the growth area of each well. Millicell EZ Slide chambers were from Merck (PEZGS0816). AAV1 volumes refer to stock per well at DIV7. Dashes indicate that the assay did not use the vector.

### SM2. Histology, immunolabeling, and image acquisition

#### *In situ* hybridization and bright-field imaging (Fig. 1A)

Free-floating sections were postfixed in 4% PFA and hybridized overnight at 60 °C with antisense or sense probes (Supplementary Table S2). After RNase A treatment and washing, bound probes were detected with an alkaline phosphatase–conjugated anti-digoxigenin antibody and NBT/BCIP.

Bright-field images were acquired with BZ-X Viewer software (Keyence, Osaka, Japan). Objectives were 4×/0.13 for overviews, 20×/0.75 for the cortex, and 10×/0.45 for the hippocampus. Cortical layers and hippocampal subfields were estimated from tissue morphology, using relative depth between the pia and white matter to help identify cortical layers. Stage coordinates and normalized cross-correlation guided registration of enlarged fields to overviews. TIFF pixel sizes determined the scale bars. For white balance, each RGB channel was scaled uniformly in high-magnification images to set the median background outside the tissue to 222 (0–255). Exposure times varied across images.

#### Cortical immunohistochemistry (Fig. 1B–E)

Once mice were immobile under isoflurane, the anesthetic mixture was administered intraperitoneally (0.1 mL per 10 g body weight). Perfusion with PBS and then 4% PFA in 0.1 M phosphate buffer (PB) was followed by overnight postfixation in the same fixative at 4 °C. Brains were cryoprotected in 15% and then 30% sucrose in 0.1 M PB for 24 h each. A sliding microtome (REM-710, Yamato Kohki, Asaka, Japan) was used for sectioning. Sections were stored at −20 °C in 30% glycerol, 30% ethylene glycol, and 40% 0.1 M PB.

Free-floating sections were washed three times in PBS and blocked for 60 min at room temperature in PBS containing 1% bovine serum albumin (BSA), 0.3% Triton X-100, and 0.1% sodium azide. Anti-ROBO1 (1:100) and anti-MAP2 (1:1000) were applied overnight at 4 °C. After three PBS washes, Alexa Fluor 488 anti-rabbit and Alexa Fluor 568 anti-mouse secondary antibodies (both 1:1000) were applied for 4.5 h at room temperature. Sections were counterstained with DAPI (1:2000) for 5 min, mounted in VECTASHIELD Vibrance Antifade Mounting Medium (H-1700, Vector Laboratories), dried overnight in the dark, and stored at 4 °C. A Leica TCS SP8 equipped with an HC PL APO CS2 63×/1.40 OIL objective (Leica Microsystems, Germany) was used for tiled z-stacks (Fig. 1B–D). Acquisition settings were held constant across all five ages for the measurements in Fig. 1E.

#### Immunocytochemistry of cultured neurons (Figs. 2 and 3)

Neurons were washed in PBS, fixed for 10 min at 37 °C in 4% PFA in PBS, washed three times in PBS, permeabilized with 0.1% Triton X-100 in PBS for 5 min at room temperature, and washed again. Blocking in 5% BSA in PBS for 20 min at room temperature preceded overnight primary antibody incubation at 4 °C. After three PBS washes and a second 20-min block, secondary antibodies were applied for approximately 1.5 h at room temperature (Supplementary Table S1).

### SM3. Imaging, fluorescence measurements, and statistical analysis

#### Fluorescence channels and acquisition settings in culture

Alexa Fluor 488 anti-rabbit and Alexa Fluor 568 anti-mouse antibodies were used for Fig. 2. For Fig. 3, Alexa Fluor 647 anti-rabbit IgG F(ab′)_2_ fragments detected ROBO1 or HOMER1. Alexa Fluor 488 and 568 anti-guinea pig antibodies detected GFP (Fig. 3A, B) and VGLUT1 (Fig. 3C, D), respectively. Phalloidin–iFluor 594 conjugate (23122, AAT Bioquest) labeled F-actin. DAPI (1:5000) was applied for 5 min. Samples were mounted in VECTASHIELD Vibrance Antifade Mounting Medium (H-1700, Vector Laboratories) and stored at 4 °C.

An HC PL APO 40×/1.30 oil objective (no. 506358) was used at 0.35-μm intervals over 1.4 μm (Fig. 2A) or 3.15 μm (Fig. 2C). An HC PL APO 100×/1.40 oil objective (no. 506372) was used at 2.5× zoom with 0.2-μm steps over 2 μm (Fig. 3A) or 1.5× zoom with 0.3-μm steps over 3.0 μm (Fig. 3C).

#### Fluorescence sampling and assignment of puncta to dendrites

For Fig. 1E, five 20-μm line ROIs followed vertical MAP2-positive apical dendrites in each field. Three circular ROIs (10-μm diameter) in adjacent regions without identifiable MAP2-positive dendrites provided background measurements. The same ROIs were used for both channels. For each channel, the mean background was subtracted from each line measurement before averaging the five corrected intensities per field and then the two field means per mouse.

For Fig. 2B, neurites were traced in α-tubulin images from origin (0) to tip (1). Both channels used the same ROIs without background subtraction. For each marker, each regional mean was normalized to the highest mean across all distal and intermediate regions.

For Fig. 3B, protrusions were identified manually in the GFP channel, and phalloidin labeling was used to define the spine ROIs. For Fig. 3D, custom scripts mapped manually placed point ROIs to nodes on EGFP-positive dendrites traced in SNT.

#### Sholl measures, statistical model, and box plots

The peak radius was the smallest radius at the maximum count. Trapezoidal integration yielded the area under the Sholl curve. The centroid and spread were the mean and variance of radii weighted by intersection counts. The model in Section 2.7 used lmerTest 3.2-1 with a natural spline (10 degrees of freedom), type III analysis of variance, and Satterthwaite degrees of freedom.

In Fig. 3B, paired differences were calculated by subtracting the GFP ratio from the ROBO1 ratio. Box plots in Figs. 2E, 2F, and 3D used geom_boxplot() in ggplot2. Boxes span the first to third quartiles (Q1 to Q3) with a median line. Whiskers reach the extreme observations within Q1 − 1.5 × IQR and Q3 + 1.5 × IQR, where IQR = Q3 − Q1. All observations, including outliers, are shown with horizontal jitter only.

## Supplementary Table S1

*SLIT1 promotes dendritic branching and increases the density of overlapping HOMER1 and VGLUT1 puncta in cultured mouse hippocampal neurons*

### Antibodies and fluorescence-labeling reagents

| **Reagent** | **Host or type** | **Supplier, catalog number, and RRID** | **Dilution** | **Application** |
|---|---|---|---|---|
| Anti-ROBO1 | Rabbit polyclonal antibody | Abcam<br>ab7279<br>RRID:AB_449561 | 1:100 (IHC); 1:1000 (ICC) | Cortical ROBO1 localization; neurite-tip localization; dendritic spine analysis |
| Anti-MAP2 | Mouse monoclonal antibody (HM-2) | Sigma-Aldrich<br>M4403<br>RRID:AB_477193 | 1:1000 | Cortical dendrites; dendritic morphometry and Sholl analysis |
| Anti-α-tubulin | Mouse monoclonal antibody (DM1A) | Sigma-Aldrich<br>T9026<br>RRID:AB_477593 | 1:5000 | Identification of immature neurites |
| Anti-HOMER1 | Rabbit polyclonal antibody | Synaptic Systems<br>160 002<br>RRID:AB_2120990 | 1:1000 | Postsynaptic puncta in mature neurons |
| Anti-VGLUT1 | Guinea pig polyclonal antibody | Synaptic Systems<br>135 304<br>RRID:AB_887878 | 1:1000 | Presynaptic puncta in mature neurons |
| Anti-GFP | Guinea pig polyclonal antibody | Frontier Institute / NITTOBO MEDICAL<br>MSFR101940<br>RRID:AB_2571575 | 1:1000 | GFP signal amplification in dendritic spines (Fig. 3A, B) |
| Anti-rabbit IgG (H+L), Alexa Fluor 488 | Goat secondary antibody | Invitrogen<br>A-11034<br>RRID:AB_2576217 | 1:1000 | Detection of rabbit primary antibodies |
| Anti-mouse IgG (H+L), Alexa Fluor 568 | Goat secondary antibody | Invitrogen<br>A-11004<br>RRID:AB_2534072 | 1:1000 | Detection of mouse primary antibodies |
| Anti-rabbit IgG (H+L), Alexa Fluor 647 | Goat F(ab′)<sub>2</sub> fragment | Invitrogen<br>A-21246<br>RRID:AB_2535814 | 1:1000 | ROBO1 (Fig. 3A, B) and HOMER1 (Fig. 3C, D) |
| Anti-guinea pig IgG (H+L), Alexa Fluor 488 | Goat secondary antibody | Invitrogen<br>A-11073<br>RRID:AB_2534117 | 1:1000 | GFP signal amplification (Fig. 3A, B) |
| Anti-guinea pig IgG (H+L), Alexa Fluor 568 | Goat secondary antibody | Invitrogen<br>A-11075<br>RRID:AB_2534119 | 1:1000 | VGLUT1 detection (Fig. 3C, D) |
| Phalloidin–iFluor 594 conjugate | F-actin-binding probe | AAT Bioquest<br>23122 | 1:1000 | Identification of F-actin-rich dendritic spines |
| DAPI | Nuclear stain | Thermo Fisher Scientific<br>62248 | 1:2000 (IHC); 1:5000 (ICC) | Nuclear counterstaining |

*ICC, immunocytochemistry. IHC, immunohistochemistry. RRID, Research Resource Identifier. All secondary antibodies were from Invitrogen (Thermo Fisher Scientific). GFP was detected by immunolabeling in Fig. 3A and B and by native EGFP fluorescence in Fig. 3C and D.*

## Supplementary Table S2

### Primers for preparing mouse *Robo1* riboprobes for *in situ* hybridization

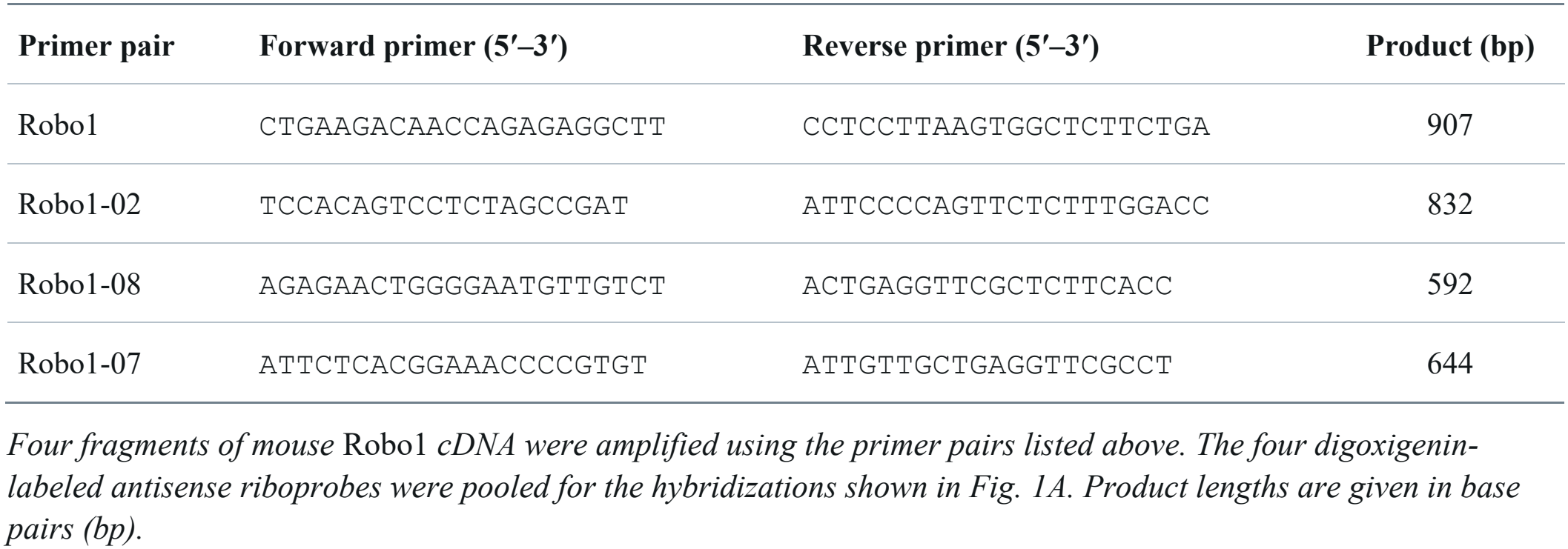

## Notes

### Competing Interest Statement

The authors have declared no competing interest.

